# Human EEG Alignment in Standard and Adversarially Trained ResNets: Representational Similarity Analysis at Matched Corruption-Induced Drift

**DOI:** 10.64898/2026.12.04.771501

**Authors:** Melika Shirian, Kianoosh Vadaei

## Abstract

Adversarially trained visual networks have been associated with improved alignment with human neural representations, yet the extent to which this relationship reflects representational stability rather than the direction of representational change remains unclear. We compare standard and adversarially trained ResNets under Gaussian noise and blur using human EEG responses to clean images from THINGS-EEG2. By matching corruption-induced representational drift, we isolate the component of geometric change orthogonal to the model’s clean representation and measure its alignment with EEG. In ResNet-50, adversarial training was associated with a small negative overall contrast (Δ*E* = −0.0050, *p* = 0.0156), concealing opposite effects of noise and blur across all ten participants. This corruption-specific pattern did not generalise to ResNet-18, where the relative ordering of the two corruptions reversed (*p* = 0.0078). Control analyses supported the ResNet-50 family-level pattern under alternative metric normalisation, visual and semantic controls, and image subsampling. These findings distinguish representational stability from the EEG-directed component of representational change and suggest that adversarial training does not confer a consistent directional advantage across the tested conditions.

## 1. Introduction

Understanding the relationship between artificial and biological visual representations remains a central question in NeuroAI. Although deep neural networks capture aspects of human visual processing, their sensitivity to input perturbations often differs from that of humans. Adversarial training offers one approach to improving model robustness and has motivated research into whether more robust visual representations also better resemble those of biological visual systems (1, 2).

However, representational stability and neural alignment describe different properties of a model. A representation may preserve its geometry under input corruption without necessarily preserving the relationships that are shared with human neural responses. Conversely, substantial representational changes may contain components that improve neural correspondence. Comparisons at identical corruption intensities do not distinguish these possibilities, since the same perturbation can induce different amounts of representational change across models.

We investigate whether adversarially trained visual networks exhibit a consistent advantage in the EEG-directed component of representational change when the magnitude of that change is matched. Using human EEG responses to clean images as a fixed reference, we compare standard and adversarially trained ResNets under Gaussian noise and blur. Our analysis separates corruption-induced representational drift from the component of geometric change aligned with EEG. We find opposing effects of noise and blur in ResNet-50 despite a negative overall contrast, with their relative ordering reversed in ResNet-18.

## 2. Related Work

### Robustness and neural alignment

Biologically inspired visual processing and noise-based training have been associated with improved robustness and neural correspondence (1, 2). However, the relationship between robustness and neural alignment depends on which representational properties are measured. Hoak et al. (3) reported a weak overall association between alignment and adversarial robustness, while Qian et al. (4) found that adversarial training increased model–model similarity without improving task-relevant similarity to macaque visual representations. Complementary studies have highlighted the distinct contributions of visual and semantic information to neural alignment (5, 6), and shown that spatial-frequency reliance alone cannot explain the robustness gains associated with neural guidance (7). These findings motivate examining specific representational properties rather than treating neural alignment as a unified consequence of robustness.

### Representational change under perturbations

Khosla et al. (8) demonstrated that axis-sensitive comparisons can distinguish biological and artificial representations beyond conventional similarity measures. McNeal and Ratan Murty (9) examined local coding axes using targeted perturbations, including comparisons at matched changes in predicted neural responses. Jiang et al. (10) similarly calibrated feature suppression by matching losses in category separability. A distinct question remains: whether differences in neural alignment under input corruption reflect the magnitude of representational change or its direction relative to a biological reference. We address this distinction by matching corruption-induced changes in each model’s own representational geometry and decomposing alignment loss into a drift-dependent baseline term and an EEG-directed component. This enables comparisons of directional alignment at matched drift magnitudes and tests whether an advantage associated with adversarial training is consistent across corruption families and model pairs.

## 3. Methodology

### 3.1 Representational Geometry

We characterise representational geometry using representational dissimilarity matrices (RDMs) (11). For each model and corruption condition, we compute pairwise cosine distances between image representations. EEG dissimilarities are defined as one minus the Pearson correlation between the corresponding neural response patterns.

The upper-triangular entries of each RDM are rank-transformed, centred, and normalised to unit length. Let *u* and *v* denote the resulting vectors for a model under clean and corrupted inputs, respectively, and let *b* denote the corresponding clean-image EEG geometry for a given participant and time window. Their inner products correspond to Spearman correlations.

We define clean and corrupted model–EEG alignment as

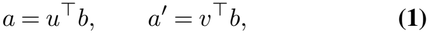

and the similarity between clean and corrupted model geometries as *c* = *u*^T^*v*. Representational drift and alignment loss are consequently defined as

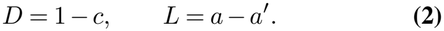

A direct comparison of *L* conflates representational drift, baseline alignment, and the direction of geometric change. To distinguish these contributions, we consider the component of *v* orthogonal to *u* and its projection onto the EEG reference:

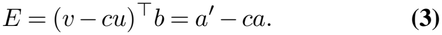

This yields the exact decomposition

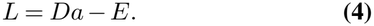

Thus, even at identical representational drift, models may exhibit different alignment losses due to differences in baseline alignment and the EEG-directed component of their geometric changes. Importantly, *E* measures a directional component rather than absolute neural alignment.

### 3.2 Matched Representational Drift

For each model and corruption family, we estimate representational drift across a range of physical corruption intensities. We then identify conditions corresponding to shared drift targets, independently of EEG alignment (Fig. 2A).

**Fig. 1.**
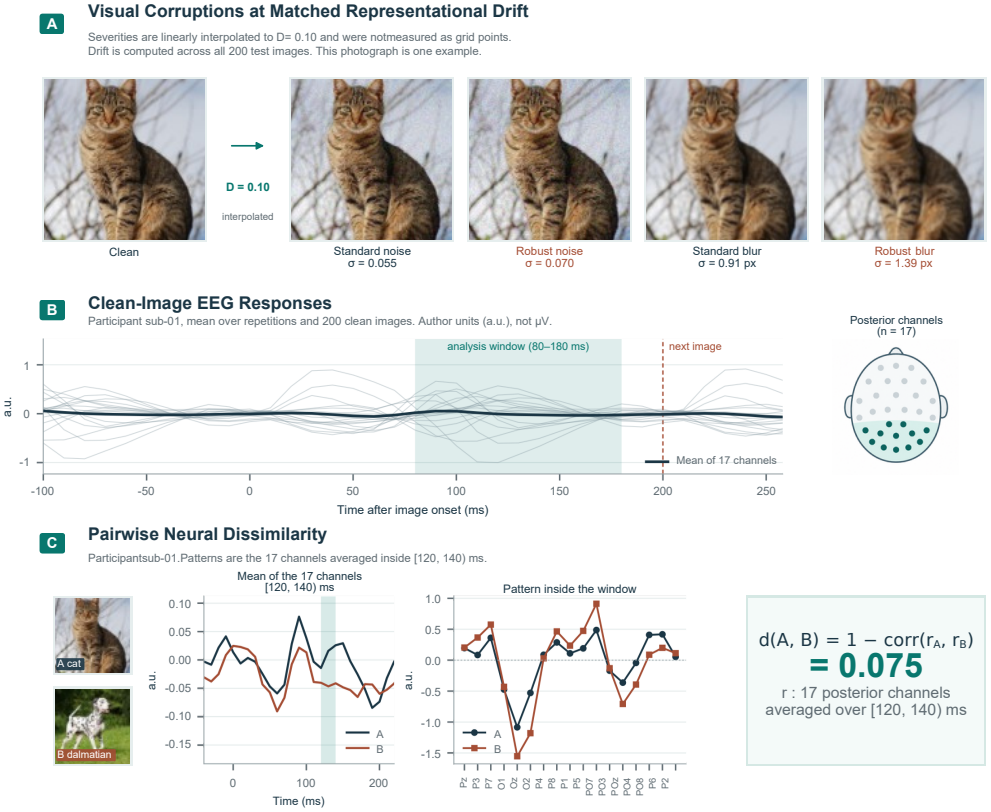
Experimental overview of EEG alignment at matched representational drift. (A) Example visual corruptions for standard and adversarially trained ResNet-50 checkpoints at severities estimated to yield *D* = 0.10. Severities are obtained through linear interpolation, with drift computed across all 200 test images. (B) Clean-image EEG responses from a representative participant (sub-01), averaged across repetitions and images. Thin lines represent individual posterior channels, the bold line indicates their mean, and the shaded region marks the analysis window (80–180 ms). (C) Construction of pairwise neural dissimilarity for two example stimuli. Response patterns across the 17 posterior channels, averaged within the [120, 140) ms window, yield a correlation distance of 0.330. Repeating this procedure across all image pairs constructs the neural representational dissimilarity matrix.

**Fig. 2.**
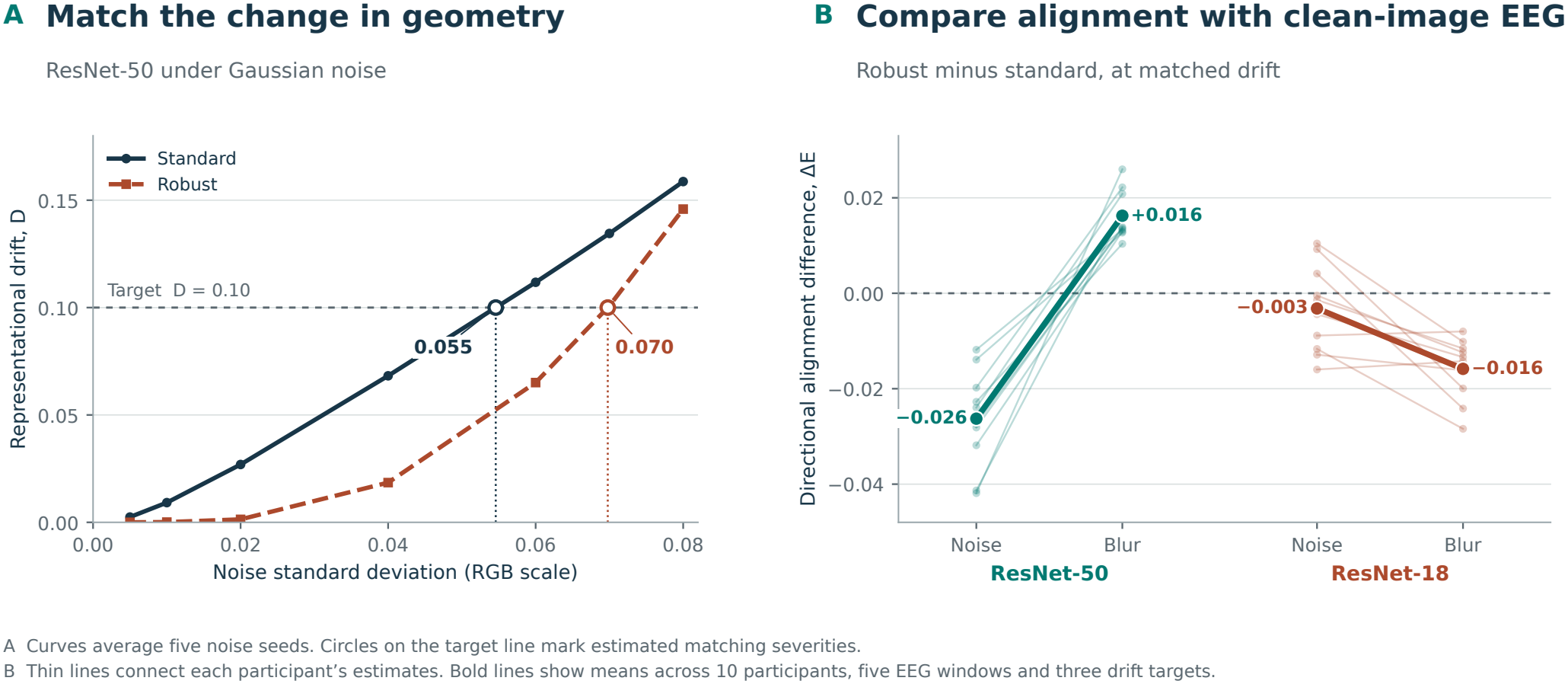
Neural alignment at matched representational drift. (A) Identical physical corruption intensities induce different amounts of representational drift in standard and adversarially trained ResNet-50 checkpoints. The curves average five Gaussian noise seeds; marked severities illustrate matching at *D* = 0.10. The quantitative analysis performs matching separately for each seed. (B) Differences in the EEG-directed component of representational change (Δ*E*) at matched drift. Thin lines represent individual participants, and bold lines represent group means. Positive values favour the adversarially trained checkpoint. The relative ordering of noise and blur reverses between the two checkpoint pairs.

Scalar alignment measurements at each target are estimated by linear interpolation between adjacent observations that bracket the desired drift. Matching is performed separately for each model and corruption seed, without extrapolation. At matched drift, we define the directional alignment contrast as

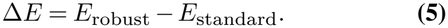

Positive values indicate a larger EEG-directed component of geometric change in the adversarially trained checkpoint. For comparison, we also report

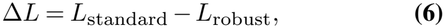

where positive values indicate a smaller alignment loss in the adversarially trained checkpoint.

Matching *D* controls the magnitude of change in rank-based representational geometry, but does not imply equivalent physical corruption or equivalent loss of semantic information. Further geometric properties and metric normalisation are described in Appendix <u>B</u>.

## 4. Experimental Setup

### 4.1. Neural Data and Models

We use the official test set of THINGS-EEG2 (12), comprising 200 natural images from distinct object concepts and EEG recordings from ten participants. We analyse 17 posterior electrodes across five non-overlapping 20 ms windows spanning [80, 180) ms after stimulus onset. EEG response patterns are averaged across repetitions and within each time window.

All neural measurements correspond to presentations of the original, uncorrupted images. Corruptions are applied exclusively to model inputs.

We evaluate frozen ImageNet-trained ResNet-50 and ResNet-18 checkpoints released by Salman et al. (13). Each architecture is represented by a standard checkpoint and a checkpoint adversarially trained under an *ℓ*_∞_ constraint of *ϵ* = 4*/*255. An additional ResNet-50 checkpoint trained at *ϵ* = 2*/*255 is included in a descriptive training-strength analysis.

Representations are extracted from the globally average-pooled output of the final residual block (`layer4`). No model is fine-tuned or fitted to EEG.

### 4.2. Corruptions and Evaluation Protocol

We consider Gaussian noise and Gaussian blur, which alter visual information through different image transformations. Noise is evaluated using five fixed, paired random seeds, while blur is deterministic. We match representational drift at *D* ∈ {0.05, 0.10, 0.20}, refining calibration intervals where necessary. All three targets and five noise seeds are supported by both primary checkpoint pairs.

Before analysing corruption-induced contrasts, we assess EEG RDM reliability using odd/even repetition splits and evaluate clean model–EEG correspondence against a stimulus-permutation null distribution. These checks establish whether the EEG geometry provides a measurable reference for the subsequent analysis.

### 4.3. Statistical Inference

Participants constitute the inferential units. Contrasts are averaged over noise seeds, drift targets, corruption families, and time windows, with equal weighting of the two corruption families.

The initial ResNet-50 analysis tests whether the mean Δ*E* differs from zero, with a predicted positive direction. Following the observed family-specific pattern, a directional prediction is formulated for ResNet-18 using

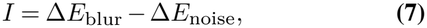

with an expected positive value.

For each planned contrast, we conduct an exact two-sided participant-level sign-flip test over all 2^10^ possible sign assignments and report 95% paired *t* confidence intervals. The ResNet-18 contrast was specified before its evaluation, based on the observed ResNet-50 pattern.

Family-specific contrasts, additional checkpoint comparisons, and sensitivity analyses are treated as descriptive or exploratory. Statistical inference is conditional on the evaluated image set and checkpoints (14).

Additional implementation details are provided in Appendix A.

## 5. Results

### 5.1. Neural Correspondence and Representational Drift

The EEG reliability and clean-correspondence criteria were satisfied, with positive median split-half reliability across all five time windows. Mean clean model–EEG alignment in ResNet-50 was 0.0594, exceeding the 95th percentile of the stimulus-permutation null distribution (0.0318). These results support the use of clean-image EEG geometry as the reference for the subsequent comparisons (Appendix C).

At identical physical corruption intensities, the two checkpoints exhibited substantially different representational drift. Under Gaussian noise with standard deviation *σ* = 0.04, mean drift was 0.0682 for the standard checkpoint and 0.0185 for the adversarially trained checkpoint. At *σ* = 0.12, this ordering reversed, with drift values of 0.2649 and 0.3634, respectively. Consequently, identical corruption intensity does not provide a consistent basis for comparing representational changes across models.

### 5.2. Directional Alignment at Matched Drift

Contrary to the initial hypothesis, the adversarially trained ResNet-50 checkpoint exhibited a smaller EEG-directed component of representational change when averaged across the two corruption families (Δ*E* = −0.00502, 95% CI [−0.00834, −0.00169], *p* = 0.0156).

However, this aggregate contrast concealed opposing family-specific patterns. Gaussian noise favoured the standard checkpoint (Δ*E* = −0.02628), whereas Gaussian blur favoured the adversarially trained checkpoint (Δ*E* = +0.01625). The corresponding family-level signs were consistent across all ten participants (Fig. 2B and Table 1).

**Table 1.** Mean alignment contrasts at matched representational drift. Bold values indicate the planned contrast for each checkpoint pair.

| Measure | ResNet-50 | ResNet-18 |
|---|---|---|
| Noise Δ*E* | −0.02628 | −0.00319 |
| Blur Δ*E* | +0.01625 | −0.01584 |
| Pooled Δ*E* | **−0.00502** | −0.00952 |
| Family contrast *I* | +0.04252 | **−0.01266** |
| Pooled Δ*L* | −0.00557 | −0.00974 |

The directional contrast should not be interpreted as a direct difference in absolute neural alignment. Mean clean RSA was 0.0570 and 0.0617 for the standard and adversarially trained checkpoints, respectively, increasing to 0.0663 and 0.0654 under matched corruption-induced drift. The mean alignment-loss contrast was Δ*L* = −0.00557.

### 5.3. Generalisation Across Checkpoint Pairs

The opposing family-specific effects in ResNet-50 motivated the prediction that the directional advantage of adversarial training would be greater under blur than under noise in ResNet-18.

This prediction was not supported. At matched drift, the mean directional contrasts were negative for both noise (Δ*E* = −0.00319) and blur (Δ*E* = −0.01584). Consequently, the family contrast was negative (*I* = −0.01266, 95% CI [−0.02055, −0.00477], *p* = 0.0078), opposing the pattern observed in ResNet-50 (*I* = +0.04252).

On drift targets and noise seeds shared by all four checkpoints, an exploratory paired comparison yielded a mean difference between the two family contrasts of *I*_50_ − *I*_18_ = 0.05518 (95% CI [0.04683, 0.06353]), with a positive difference in every participant.

### 5.4. Sensitivity and Control Analyses

To examine whether the ResNet-50 pattern was driven by shared visual or categorical structure, we residualised the model and EEG geometries against spectral, Gabor texture, and category-based RDMs. On the same 152-image subset, the noise contrast remained negative (−0.02624 before and −0.02936 after adjustment), while the positive blur contrast was attenuated (+0.01235 to +0.00704). The family-level pattern therefore persisted, although its magnitude was sensitive to the controlled representational structure.

A normalised directional metric, *Q*, preserved the original family-level signs in every participant. Furthermore, all twenty 160-image subsets preserved the negative noise and positive blur contrasts at the group level, whereas the pooled contrast remained negative in fifteen subsets.

The reversal in the relative ordering of noise and blur between checkpoint pairs persisted when any single drift target or time window was excluded. Alternative interpolation using monotonic cubic interpolation also preserved the original ResNet-50 pattern.

Finally, an intermediate adversarially trained ResNet-50 checkpoint exhibited family-specific contrasts between those of the standard and *ϵ* = 4*/*255 checkpoints, suggesting a training-strength-dependent pattern within the evaluated checkpoints.

Full control and sensitivity results are provided in Appendix D.

## 6. Discussion and Conclusion

Our findings distinguish representational stability from the EEG-directed component of representational change. Controlling the magnitude of corruption-induced drift does not reveal a consistent directional advantage for adversarially trained visual networks. Instead, the observed relationship depends on the corruption family and the checkpoint pair under consideration.

The opposing effects of noise and blur in ResNet-50 suggest that different input transformations can alter neural correspondence differently, even when their effects on overall representational geometry are matched. Their persistence after visual and categorical residualisation indicates that the pattern is not fully accounted for by the specific nuisance representations examined here. However, the attenuation of the blur contrast suggests that these properties may contribute to the observed differences. Identifying the underlying visual features requires further investigation.

Several limitations constrain the interpretation. First, EEG was recorded exclusively for clean images. Our analysis therefore measures changes relative to a fixed neural reference rather than the correspondence between model and human responses to corrupted stimuli. Second, each training condition is represented by a single checkpoint, preventing causal attribution of the observed differences to adversarial training strength or architectural depth. The statistical results are also conditional on the selected images, layer, and temporal interval.

Finally, session provenance could not be verified in the released preprocessed EEG arrays, limiting reliability assessment to repetition-based splits. Matched-drift estimates were obtained through interpolation; although the available calibration checks and interpolation sensitivity analysis support their stability, direct validation of directional alignment at the estimated matching severities was not performed.

Taken together, these findings highlight the importance of considering both the magnitude and direction of representational change when evaluating artificial visual systems against biological representations. Extending this approach to independent model initialisations, additional corruption families, and neural responses to corrupted stimuli may clarify which properties of robust visual representations contribute to their correspondence with human vision.

## Appendix

### A. Experimental and Implementation Details

#### A.1. EEG Data and Preprocessing

The analysis uses the official THINGS-EEG2 test set, which contains 200 images from distinct object concepts, presented repeatedly to ten participants (12). We use the author-preprocessed EEG arrays and their accompanying channel names and time coordinates.

The released preprocessing includes session-wise multivariate noise normalisation. We therefore do not apply additional whitening. Neural response patterns are constructed from 17 posterior electrodes by averaging the responses within each of five consecutive 20 ms windows: [80, 100), [100, 120), [120, 140), [140, 160), and [160, 180) ms.

Stimulus identities are aligned using the released metadata. Catch trials are excluded. The resulting RDMs contain 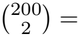 19,900 unique pairwise dissimilarities.

The released preprocessed arrays shuffle the repetition axis and do not provide an aligned session-event table. Session membership could therefore not be independently verified. Reliability is assessed using an odd/even repetition split, rather than a session-based split.

This study uses publicly available EEG data and involves no new human data collection.

#### A.2. Model Checkpoints

All checkpoints are obtained from the publicly released MadryLab robust ImageNet model collection (13). Table 2 summarises the evaluated models.

**Table 2.** Evaluated model checkpoints.

| Architecture | Training | ϵ | Features |
|---|---|---|---|
| ResNet-50 | Standard | 0 | 2048 |
| ResNet-50 | Adversarial | 2/255 | 2048 |
| ResNet-50 | Adversarial | 4/255 | 2048 |
| ResNet-18 | Standard | 0 | 512 |
| ResNet-18 | Adversarial | 4/255 | 512 |

**Table 3.**
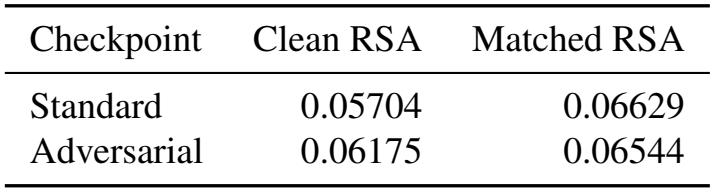
Clean and matched-corruption RSA for ResNet-50. Values are averaged across participants and the evaluated conditions.

| Checkpoint | Clean RSA | Matched RSA |
|---|---|---|
| Standard | 0.05704 | 0.06629 |
| Adversarial | 0.06175 | 0.06544 |

The clean and corrupted representations are extracted using global average pooling of the final residual block. Model parameters remain fixed throughout the study.

Images are resized to 224 × 224 pixels using antialiased resizing while retaining the full image field. Corruptions are applied in

RGB space before checkpoint-specific input normalisation. Checkpoint integrity, representation dimensionality, stimulus order, and numerical validity are checked before the main analysis.

#### A.3. Corruption Parameters

Gaussian noise is generated using a standard normal noise field *η* scaled by the corruption severity *σ*:

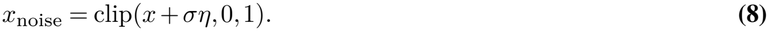

For each image and seed, the same noise field is reused across corruption intensities and model checkpoints. Gaussian blur is defined as

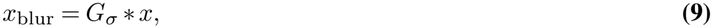

where *G*_*σ*_ denotes a Gaussian kernel. We use reflection padding and kernel radius ⌈3*σ*⌉. The initial severity grids are

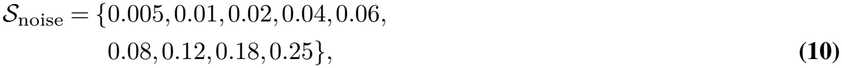

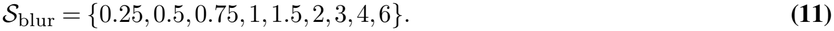

Noise is evaluated with five fixed seeds. Blur is deterministic. Noise severity is expressed on the [0, 1] RGB scale, whereas blur severity is expressed in pixels.

#### A.4. Drift Calibration

Drift matching is performed separately for each checkpoint, corruption family, and noise seed. For a target *D*^*^, the first adjacent increasing-severity interval satisfying *D*_lo_ ≤ *D*^*^ ≤ *D*_hi_ is selected. Exact observed matches are retained without interpolation.

For a scalar endpoint *z*, its matched estimate is

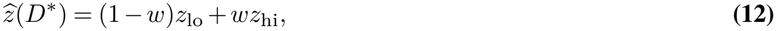

where

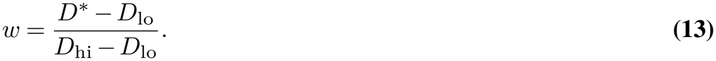

Intervals wider than 0.08 in drift are refined using additional midpoint severities within the predefined refinement budget. No extrapolation is permitted, and only scalar endpoints, rather than feature vectors or RDM entries, are interpolated.

Comparisons require shared support across the relevant checkpoints. The primary analysis requires at least two common drift targets and four paired noise seeds. In the completed analysis, all three targets and all five noise seeds were available, including the comparison across all four primary checkpoints.

#### A.5. Statistical Protocol

Before evaluating corruption-induced contrasts, we assess two properties of the EEG reference: split-half RDM reliability and clean model–EEG correspondence.

The reliability criterion requires positive median reliability in at least three of the five time windows. Clean correspondence is evaluated using 1,000 stimulus-identity permutations, with identical permutations applied across participants, models, and time windows.

Participant-level estimates are obtained by averaging over paired noise seeds, common drift targets, corruption families, and time windows. The corruption families receive equal weight.

For participant contrasts *δ*_1_, …, *δ*_*n*_, the exact two-sided sign-flip probability is

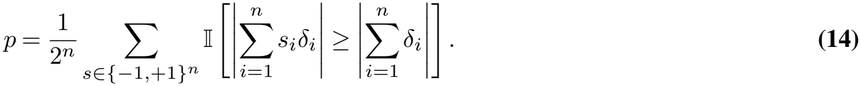

We additionally report 95% *t* confidence intervals on participant-level contrasts and leave-one-participant-out estimates. No participants were excluded from the primary comparisons.

### B. Geometric Properties and Metric Normalisation

#### B.1. Decomposition of Alignment Loss

Let *u, v*, and *b* denote unit-normalised rank-transformed RDM vectors for clean model, corrupted model, and clean-image EEG geometries, respectively.

Writing *c* = *u*^T^*v*, the corrupted geometry can be decomposed as

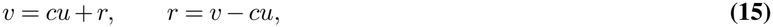

where *r* is orthogonal to the clean geometry:

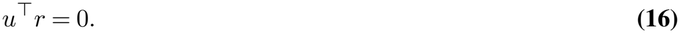

The corrupted model–EEG alignment is therefore

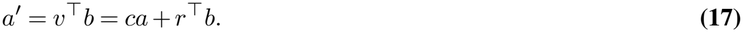

Defining *E* = *r*^T^*b* gives

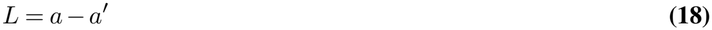

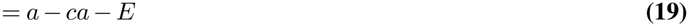

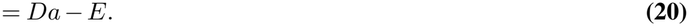

The squared Euclidean displacement between the normalised geometries is

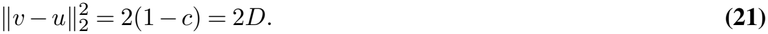

Thus, matching *D* also matches the Euclidean displacement in the unit-normalised, rank-transformed RDM space. For the orthogonal component,

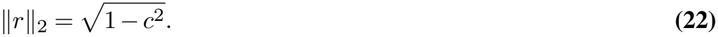

At matched drift, this norm is identical across the compared models. Nevertheless, *E* remains a projection onto the EEG reference and should not be interpreted as a fully baseline-independent angular measure.

#### B.2. Normalised Directional Metric

To assess sensitivity to the scale of *E*, we additionally remove the component of the EEG reference parallel to the clean model geometry:

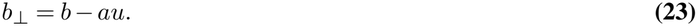

The cosine similarity between the two orthogonal components is

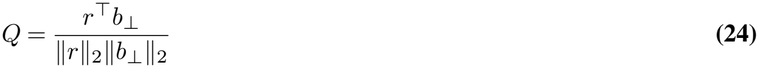

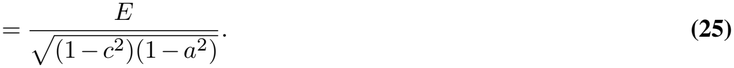

This expression separates the angular relationship from the magnitudes of the orthogonal components. Equivalently,

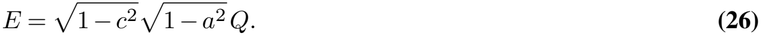

The normalised metric is evaluated only when its denominator is positive. We define the corresponding checkpoint contrast as

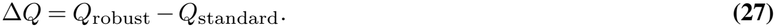

Although *Q* provides a normalised directional measure, its orthogonal components are defined relative to each model’s own clean geometry. It is therefore used as a sensitivity analysis rather than a replacement for the primary endpoint.

### C. Extended Experimental Results

#### C.1. EEG Reliability and Baseline Alignment

All ten participants satisfied the required data-integrity checks. Median split-half RDM reliability was positive in all five time windows, exceeding the predefined minimum of three windows.

Mean clean model–EEG alignment across the primary ResNet-50 checkpoints was 0.05939, compared with a permutation-null 95th percentile of 0.03180. Figure 3 presents the reliability and baseline-alignment results.

**Fig. 3.**
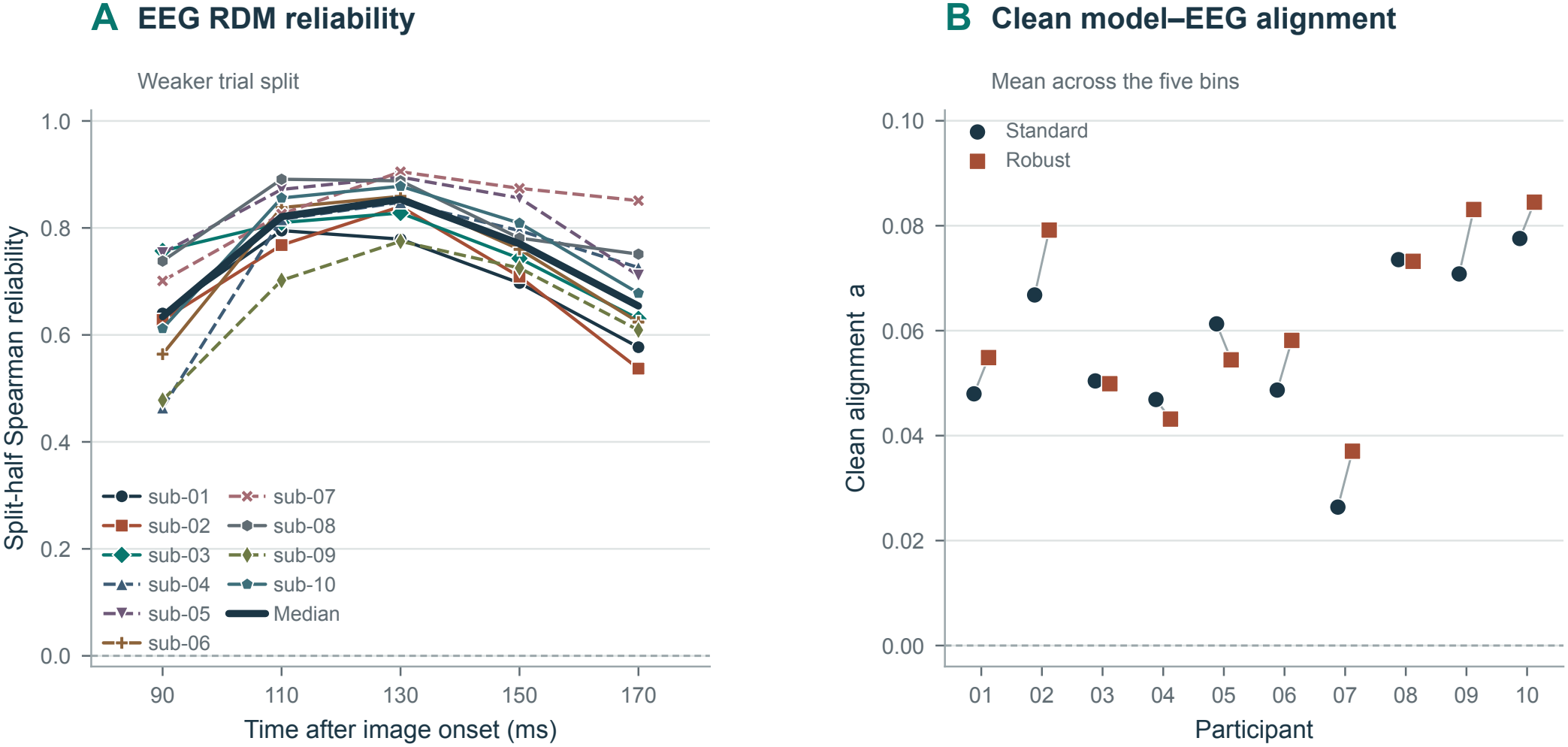
Reliability and baseline model–EEG alignment. (A) Participant-level split-half reliability of clean-image EEG RDMs across the five time windows. Reliability is based on odd/even repetitions, not verified independent sessions. (B) Clean-image RSA for standard and adversarially trained ResNet-50 checkpoints, averaged across time windows.

#### C.2. Physical Corruption Sweeps

Figure 4 shows the relationship between corruption severity and representational drift for the primary ResNet-50 checkpoints.

**Fig. 4.**
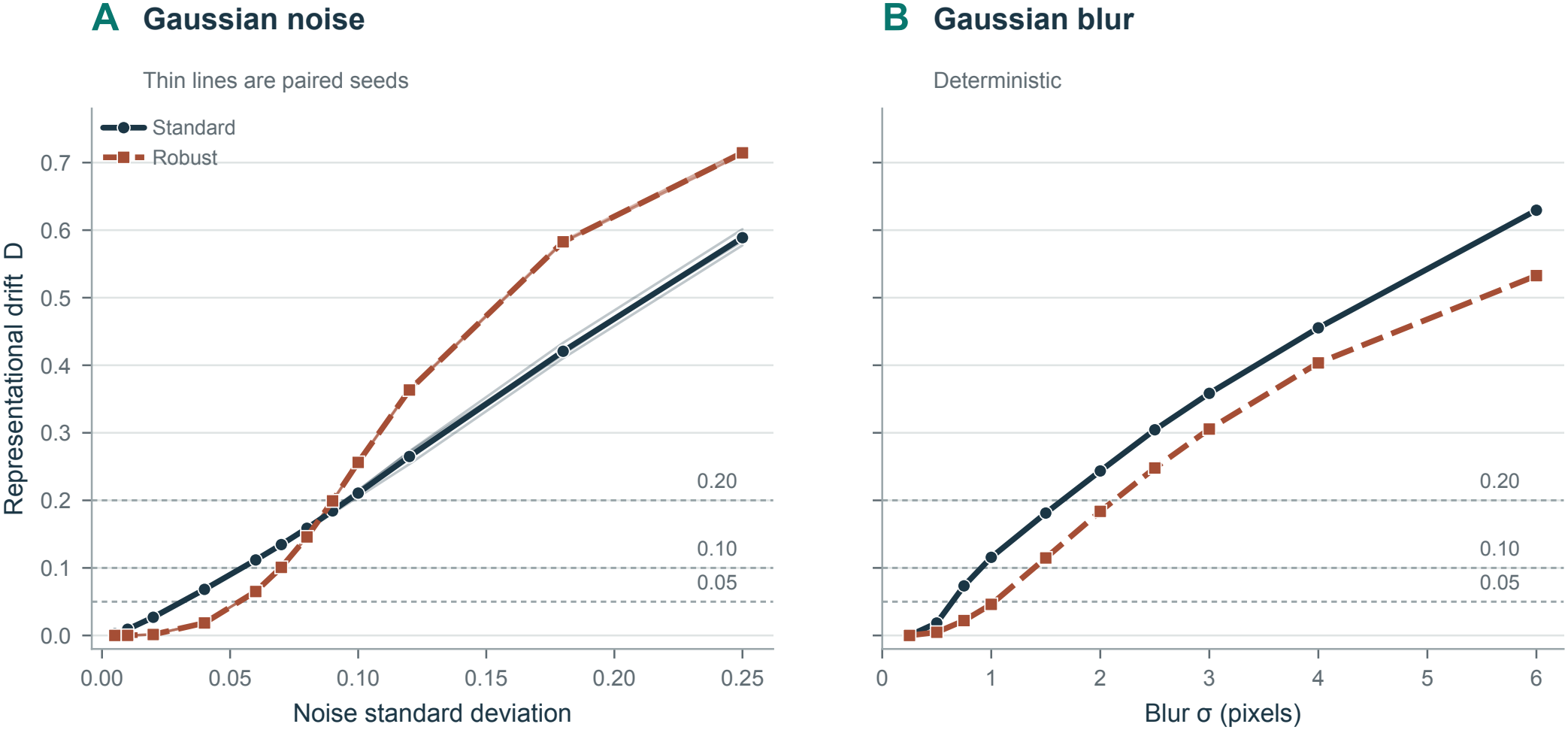
Representational drift at identical physical corruption severity. Drift is evaluated under (A) Gaussian noise and (B) Gaussian blur. Thin noise curves correspond to individual paired seeds. Horizontal reference lines indicate the three common drift targets used in the matched analysis.

The ordering of the checkpoints depends on corruption severity, demonstrating that adversarial training does not uniformly reduce representational drift under the evaluated Gaussian noise conditions.

#### C.3. Directional Alignment and Alignment Loss

Figure 5 presents the participant-level directional alignment and alignment-loss contrasts for ResNet-50.

**Fig. 5.**
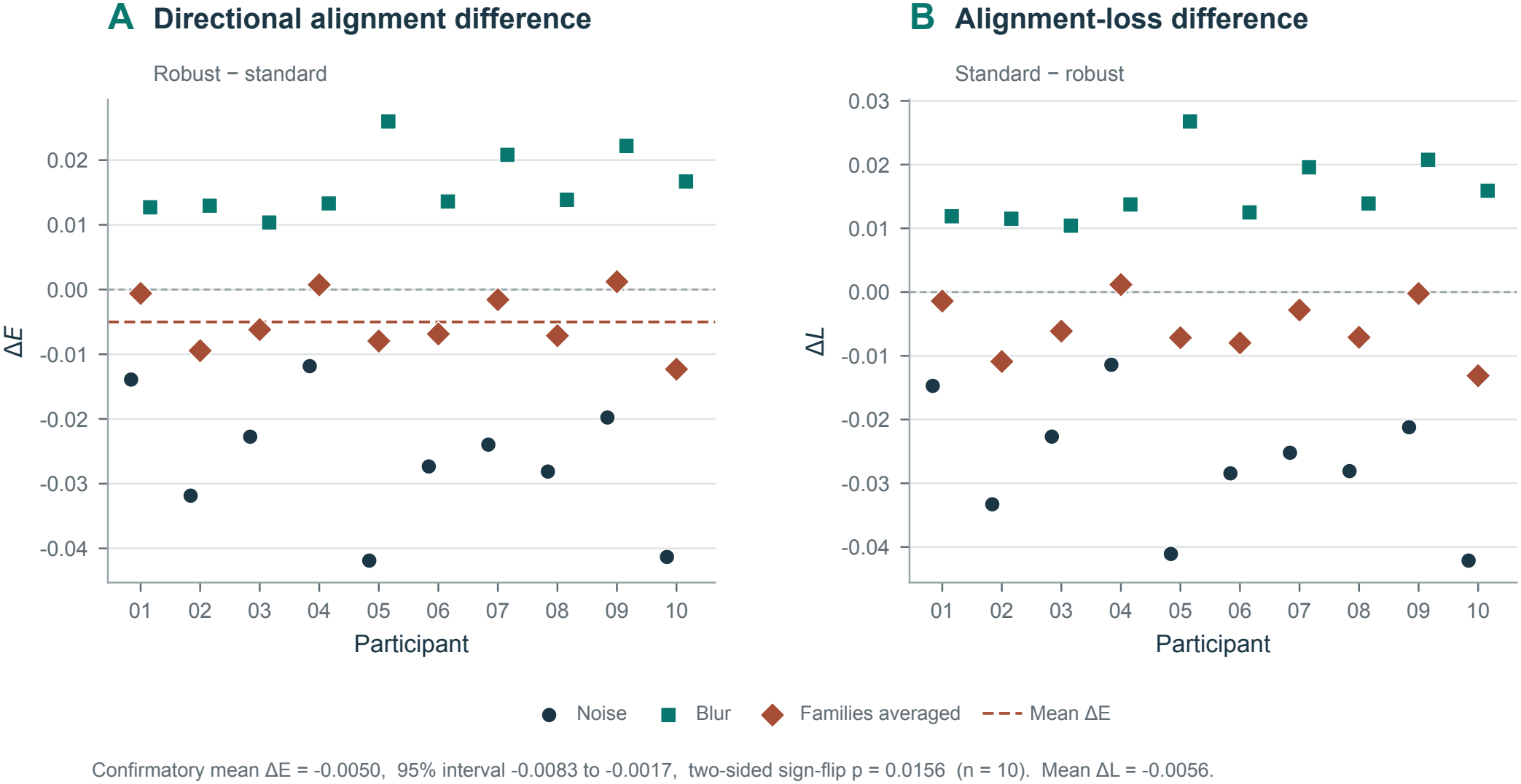
Participant-level alignment contrasts for ResNet-50. (A) Directional alignment difference Δ*E* = *E*_robust_ *−E*_standard_. (B) Alignment-loss difference Δ*L* = *L*_standard_ *−L*_robust_. Positive values favour the adversarially trained checkpoint under the corresponding measure.

The mean directional contrast was negative for eight participants and positive for two. In contrast, the noise and blur family-level effects exhibited consistent but opposing signs across all ten participants.

#### C.4. Participant-Level Cross-Pair Comparison

Table 4 reports the family contrast *I* for each participant under the two checkpoint pairs. All comparisons use the same three drift targets and five paired noise seeds.

**Table 4.** Participant-level family contrasts on four-checkpoint common support.

| Participant | *I*<sub>R50</sub> | *I*<sub>R18</sub> |
|---|---|---|
| 01 | +0.02661 | −0.02918 |
| 02 | +0.04481 | +0.00174 |
| 03 | +0.03310 | −0.01196 |
| 04 | +0.02515 | −0.02828 |
| 05 | +0.06785 | −0.00329 |
| 06 | +0.04094 | −0.01015 |
| 07 | +0.04479 | −0.02058 |
| 08 | +0.04199 | −0.00898 |
| 09 | +0.04197 | +0.00086 |
| 10 | +0.05802 | −0.01673 |
| Mean | +0.04252 | −0.01266 |

**Table 5.** Visual and semantic control results for ResNet-50. Raw and adjusted results on 152 images share identical support.

| Condition | Noise | Blur | Pooled |
|---|---|---|---|
| Full set | −0.02628 | +0.01625 | −0.00502 |
| Raw subset | −0.02624 | +0.01235 | −0.00695 |
| Adjusted | −0.02936 | +0.00704 | −0.01116 |

**Table 6.** Sensitivity to directional metric normalisation in ResNet-50.

| Condition | Δ*E* | Δ*Q* |
|---|---|---|
| Noise | −0.02628 | −0.05772 |
| Blur | +0.01625 | +0.02845 |
| Pooled | −0.00502 | −0.01464 |

**Table 7.** Directional alignment contrasts relative to the standard ResNet-50 checkpoint.

| Training ϵ | Noise | Blur |
|---|---|---|
| 0 | 0.00000 | 0.00000 |
| 2/255 | −0.01957 | +0.00671 |
| 4/255 | −0.02628 | +0.01625 |

**Table 8.** Distribution of group-level contrasts across twenty 160-image subsets.

| Contrast | Minimum | Maximum | Sign retained |
|---|---|---|---|
| Noise | −0.03580 | −0.01706 | 20/20 |
| Blur | +0.00257 | +0.02740 | 20/20 |
| Pooled | −0.01564 | +0.00504 | 15/20 |

**Table 9.** Family contrasts following the exclusion of individual drift targets or time windows.

| Excluded condition | ResNet-50 | ResNet-18 |
|---|---|---|
| None | +0.04252 | −0.01266 |
| *Drift targets* |  |  |
| *D* = 0.05 | +0.05746 | −0.00892 |
| *D* = 0.10 | +0.04317 | −0.01070 |
| *D* = 0.20 | +0.02693 | −0.01835 |
| *Time windows (ms)* |  |  |
| 80–100 | +0.04533 | −0.01531 |
| 100–120 | +0.04169 | −0.01178 |
| 120–140 | +0.03562 | −0.01078 |
| 140–160 | +0.03949 | −0.00819 |
| 160–180 | +0.05050 | −0.01722 |

**Table 10.**
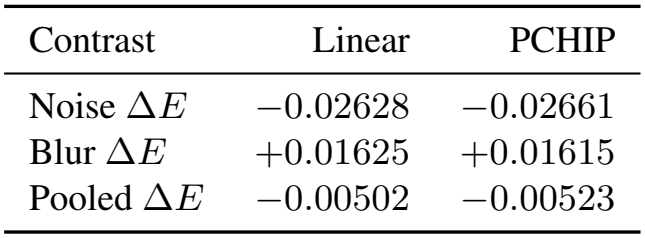
Sensitivity of the ResNet-50 directional contrast to interpolation method.

| Contrast | Linear | PCHIP |
|---|---|---|
| Noise Δ*E* | −0.02628 | −0.02661 |
| Blur Δ*E* | +0.01625 | +0.01615 |
| Pooled Δ*E* | −0.00502 | −0.00523 |

The ResNet-50 family contrast was positive for every participant, whereas the ResNet-18 contrast was negative for eight of ten participants.

The exploratory paired difference *I*_R50_ − *I*_R18_ was positive for every participant, with mean 0.05518 and 95% CI [0.04683, 0.06353].

Leave-one-participant-out estimates of the primary ResNet-50 contrast ranged from −0.00571 to −0.00421. For the planned ResNet-18 family contrast, the corresponding estimates ranged from −0.01426 to −0.01082. Neither planned contrast changed sign following the exclusion of any single participant.

### D. Sensitivity and Control Analyses

#### D.1. Visual and Semantic Controls

To investigate potential contributions of shared visual and categorical structure, we construct three nuisance RDMs from the original images: spectral-band energy, multi-scale and multi-orientation Gabor energy, and object category membership obtained from THINGSplus (15).

Let *X* contain the rank-transformed nuisance RDM vectors and an intercept. For each rank-transformed model or EEG vector

*z*, we compute

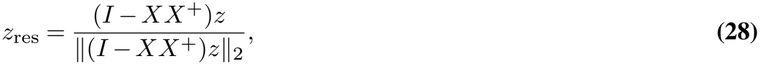

where *X*^+^ denotes the Moore–Penrose pseudoinverse. Residual vectors are centred and normalised without further rank transformation.

Representational drift is recomputed in the residualised geometry, and matching is repeated using the same drift targets. Raw and adjusted contrasts are compared on identical stimulus, target, and seed support.

Category annotations were available for 152 of the 200 images. The resulting comparison retained 900 matched participant-level condition cells. No nuisance columns were dropped.

The negative noise contrast persisted in all ten participants following adjustment. The positive blur contrast persisted in eight participants, with a reduced group-level magnitude.

The nuisance design exhibited a relatively large reported condition number (3.64 × 10^3^), warranting caution when interpreting individual nuisance contributions. Consequently, this analysis is interpreted as a joint descriptive control rather than an estimate of causal mediation by particular visual properties.

#### D.2. Metric Sensitivity and Session Provenance

We repeat the matched-drift comparison for ResNet-50 using the normalised directional metric defined in Eq. 25. No undefined denominators were encountered in the evaluated conditions.

The family-specific signs were preserved under normalisation for all ten participants. This indicates that the ResNet-50 pattern is not dependent on the particular magnitude scaling of *E*. The two metrics differ in scale, and their numerical magnitudes should not be directly compared.

An additional cross-validated neural distance analysis based on independent recording sessions was considered. However, session membership could not be verified from the released preprocessed arrays, as the repetition axis had been shuffled and no aligned session-event table was available.

The independent-session analysis was therefore deliberately omitted. The reported odd/even repetition split is not interpreted as an independent-session validation.

#### D.3. Adversarial Training Strength

We examine an additional ResNet-50 checkpoint adversarially trained at *ϵ* = 2/255. The three checkpoints share the same drift targets and paired noise seeds.

For each training strength, we compute the directional contrast relative to the standard checkpoint.

The intermediate checkpoint exhibited directional contrasts between those of the standard and *ϵ* = 4/255 checkpoints for both corruption families.

This pattern is consistent with increasing family-specific differences across the evaluated training strengths. However, because only one checkpoint is available for each strength, the analysis does not establish a general monotonic or causal relationship.

#### D.4. Image-Subset Sensitivity

To assess sensitivity to stimulus selection, we repeat the ResNet-50 analysis on twenty deterministically selected subsets of 160 images from the original 200-image set.

For each subset, we restrict the corresponding RDMs to the selected images, recompute ranks, reconstruct representational drift, and repeat the matching procedure. Subset membership is shared across checkpoints, participants, corruptions, and time windows.

All twenty subsets retained the original group-level signs for noise and blur. The negative pooled contrast was retained in fifteen subsets, indicating greater sensitivity of the aggregate effect to stimulus selection.

The subsets overlap and are drawn from the same original image set. These results therefore quantify descriptive stimulus sensitivity rather than independent replication or statistical generalisation to new images.

#### D.5. Drift-Target and Temporal Sensitivity

We conduct a descriptive leave-one-condition-out analysis to assess whether the reversal in the family contrast between checkpoint pairs is driven by a single drift target or time window.

For each exclusion, the participant-level family contrasts are recomputed by averaging over the remaining supported conditions. Across all exclusion conditions, the family contrast remained positive for ResNet-50 and negative for ResNet-18. The aggregate reversal is therefore not dependent on the inclusion of any single drift target or time window.

This does not imply that the same family-specific ordering is present at every individual drift target or time window. The analysis assesses sensitivity of the aggregated contrast and is not an independent test of temporal or severity-specific effects.

#### D.6. Interpolation Validation

To assess local calibration accuracy, two additional corruption severities were evaluated for the standard ResNet-50 checkpoint and withheld from the matching grid.

The absolute discrepancies between measured drift and its linear prediction were 1.53 × 10^−4^ for Gaussian noise and 9.22 × 10^−4^ for Gaussian blur.

These checks evaluate local drift calibration, rather than the accuracy of the interpolated directional alignment contrast itself. We additionally investigate sensitivity to the interpolation function by replacing linear interpolation with a piecewise cubic Hermite interpolating polynomial (PCHIP) on the contiguous increasing portion of each measured drift curve containing the selected matching interval.

The pooled PCHIP estimate yielded a 95% CI of [−0.00859, −0.00186], compared with [−0.00834, −0.00169] under the primary linear interpolation procedure.

The family-specific signs and overall direction of the contrast were preserved.

An optional direct matched-drift check, designed to evaluate new model forwards at estimated matching severities for *D* = 0.10, was disabled in the completed run and was not performed.

Accordingly, the interpolation sensitivity analysis does not establish agreement between interpolated directional scores and directly measured scores at the target matching conditions.

